# Transplantation of allogeneic specific TCR-engineered T cells for universal mechano-sensitized immunotherapies

**DOI:** 10.64898/2026.12.06.771671

**Authors:** Tianqi Huang, Sifan Wang, Lan Li, Biling Pei, Xiaojing Wang, Jianglai Wang, Xiang Zhao

## Abstract

Allogeneic CAR-T cell therapies have been extensively developed to establish universal cell therapy, particularly for hematological malignancies. In contrast, allogeneic TCR-T cell therapies targeting intracellular antigens have not been comprehensively investigated as a universal treatment modality for solid tumors. In this study, we introduce the transplantation of allogeneic specific TCR-engineered (TASTE) T cells as a platform for universal TCR-T cell therapy. To mitigate transplantation rejection, we implemented two strategies: the first involved knocking out β-2-microglobulin, CIITA and TRAC genes while overexpressing HLA-E; the second entailed knocking out HLA-A/B, CIITA and TRAC genes. By transducing mechano-sensitized TCRs into these genetically edited T cells, we developed universal mechano-sensitized TCR-T cell therapies that demonstrated effective tumor control in two solid tumor models. This approach holds potential to advance the development of “off-the-shelf” T cell therapies targeting intracellular antigens in the treatment of solid tumors.

## Introduction

T lymphocytes are pivotal in the eradication of viral infections and malignant cells. The targeting and genetic modification of T cells have yielded numerous efficacious approaches for cancer treatment. For example, by inhibiting immune checkpoints such as PD-1, CTLA-4, and LAG-3, T cells can attenuate inhibitory signaling pathways and become activated within the tumor microenvironment [1]. The blockade of immune checkpoints has fundamentally transformed therapeutic paradigms in cancer immunotherapy.

Additionally, T cells can be engineered to express tumor antigen-specific receptors, thereby redirecting their specificity and harnessing them as targeted agents against tumor cells. These tumor antigen-specific receptors have been employed to transduce T cells for adoptive cell transfer therapies aimed at combating cancer. Among these, chimeric antigen receptor (CAR) T cell therapy represents one of the most successful modalities. CARs typically comprise a tumor antigen-specific single-chain variable fragment (scFv), a hinge region, a transmembrane domain, intracellular signaling domains such as CD28 or 4-1BB, and the CD3ζ signaling domain, rendering CARs synthetic rather than natural immune receptors [2]. CAR-T therapies have received regulatory approval for the treatment of B cell lymphoma and multiple myeloma [3], and have been extensively applied in hematological malignancies, solid tumors, and autoimmune disorders [4–7]. Substantial research efforts have focused on enhancing CAR-T cell persistence and effector functions, including strategies such as cytokine overexpression, transcription factor modulation, and manipulation of neurotransmitter pathways [8–12].

T-cell receptor-engineered T (TCR-T) cell therapy constitutes another form of adoptive cell transfer, particularly relevant for solid tumors [13,14]. TCR-T cells utilize the native TCR architecture for antigen recognition and initiation of downstream signaling cascades. Recently, TCR-T therapies have gained approval for the treatment of solid tumors [15]. However, TCR-T approaches may encounter limitations in potency when targeting self-peptide tumor antigens due to central tolerance mechanisms. While affinity maturation of TCRs can generate variants with enhanced potency, this has occasionally resulted in off-target fatal toxicities in clinical trials [16–18]. Emerging mechano-sensitized TCRs offer an alternative by enabling the generation of low-affinity yet high-potency TCR variants without eliciting off-target toxicities [14,19,20].

A significant challenge associated with adoptive cell transfer therapies is their high cost. Since these therapies typically employ autologous immune cells, the production of receptor-engineered T cells is highly individualized, rendering the manufacturing process labor-intensive, time-consuming, and expensive. An alternative strategy involves gene editing to abrogate graft-versus-host (GvH) and host-versus-graft (HvG) reactions in allogeneic donor T cells. In the context of CAR-T therapy, universal CAR-T cells have been proposed for treating hematological malignancies and autoimmune diseases [21–23]. These T cells often undergo gene editing to disrupt TCR and HLA class I/II expression, although this may provoke natural killer (NK) cell-mediated toxicity due to residual low-level HLA expression. Another approach involves utilizing NK cells to generate CAR-NK or TCR-NK cells, as NK cells are associated with a lower risk of graft-versus-host disease (GvHD) [24,25].

To date, limited research has addressed the development of universal TCR-T therapies. A recent study employed lipid nanoparticle (LNP) and adeno-associated virus (AAV)-mediated gene editing targeting TCR and HLA loci to generate universal TCR-T cells, though this was only evaluated *in vitro* for hematological malignancies [26]. Another investigation utilized hematopoietic stem and progenitor cell (HSPC)-derived TCR-T cells to treat solid tumors *in vivo*; however, this approach is technically complex, time-intensive, and raises concerns regarding the fidelity of T cell differentiation [27]. The use of readily accessible peripheral blood mononuclear cells (PBMCs) from healthy donors could expedite the clinical translation of universal TCR-T therapies. To our knowledge, no universal TCR-T therapy derived from healthy donor PBMCs has been evaluated *in vivo* for solid tumor treatment.

In this study, we present a universal TCR-T cell therapy strategy for solid tumors, termed transplantation of allogeneic specific TCR-engineered (TASTE) T cells. We demonstrate that simultaneous knockout of TRAC, HLA-A, HLA-B, and CIITA effectively abrogates the majority of TCR and HLA class I/II expression in T cells, thereby mitigating graft-versus-host disease (GvHD) and host-versus-graft rejection (HvGR) toxicities. An alternative approach involving knockout of TRAC, β2-microglobulin, and CIITA combined with overexpression of HLA-E similarly reduced GvHD and HvGR. Tumor antigen-specific mechano-sensitized TCRs transduced into these edited cells exhibited enhanced cytotoxicity against tumor cells both *in vitro* and *in vivo*. Consequently, TASTE represents the first PBMC-based universal TCR-T cell therapy demonstrating efficacy against solid tumors *in vivo*, offering a cost-effective, off-the-shelf, and potent therapeutic option for solid tumor treatment.

## Results

### Generation of TASTE-T Cells

Two distinct methodologies were employed to generate TASTE-T cells. The first approach involved CRISPR-Cas9 ribonucleoprotein (RNP) electroporation-mediated knockout of β-2-microglobulin, CIITA, and TRAC in T cells (hereafter referred to as 3KO), followed by exogenous overexpression of tumor-specific TCR and HLA-E (Figure 1A). The second approach entailed knockout of HLA-A, HLA-B, CIITA, and TRAC via CRISPR-Cas9 RNP electroporation (hereafter termed 4KO), followed by exogenous expression of tumor-specific TCR (Figure 1B). The β-2-microglobulin knockout was designed to abrogate total HLA Class I expression, while CIITA knockout eliminated HLA Class II expression. Targeted knockout of HLA-A and HLA-B specifically reduced their expression, thereby mitigating host-versus-graft rejection (HvGR). Given that β-2-microglobulin knockout may substantially diminish HLA Class I expression and provoke natural killer (NK) cell-mediated cytotoxicity, HLA-E was overexpressed in the first strategy to counteract this effect. TRAC knockout was implemented to eliminate endogenous TCR expression, thereby preventing graft-versus-host disease (GvHD). Both 3KO and 4KO strategies achieved relatively high gene editing efficiencies (Figures 1C, D).

**Figure 1.**
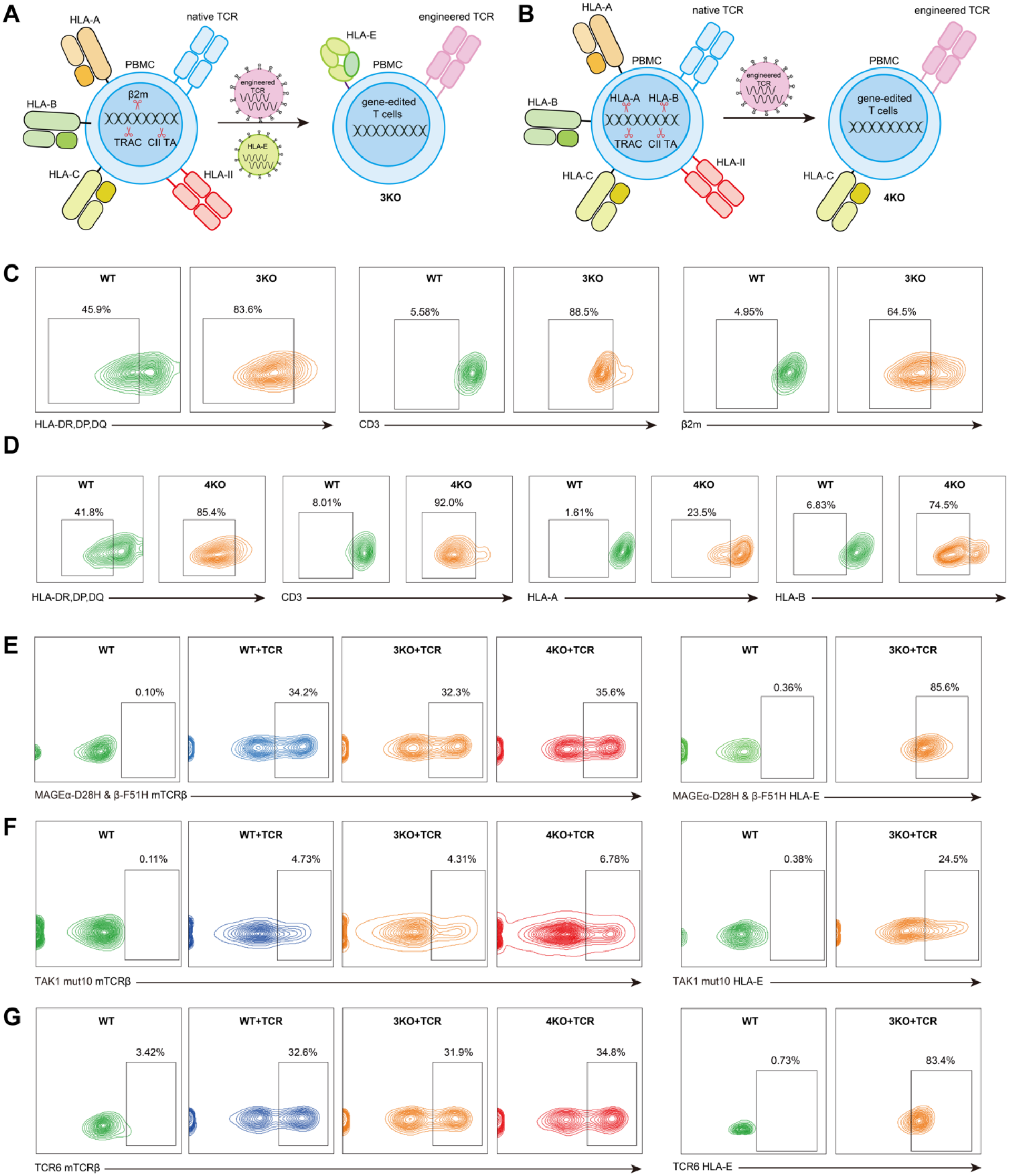
Generation of gene-edited T cells (3KO and 4KO) and validation of engineered TCR and HLA-E expression. (A, B) Schematic representation of the generation of 3KO (A) and 4KO (B) gene-edited T cells. Endogenous TCR and HLA molecules in PBMCs were knocked out via gene editing, followed by the introduction of an engineered TCR. (C, D) Flow cytometric evaluation of gene knockout efficiency in 3KO (C) and 4KO (D) cells. The expression levels of HLA-DR/DP/DQ, CD3, and β2m (C), as well as HLA-DR/DP/DQ, CD3, HLA-A, and HLA-B (D) were assessed. Numbers within the gates indicate the percentages of the corresponding cell populations. (E, F, G) Flow cytometric analysis of the positive rates of engineered TCR (mTCRβ positive) and HLA-E in different TCR-T cell groups. The expression was evaluated in MAGEα-D28H & β-F51H (E), TAK1 mut10 (F), and TCR6 (G) TCR-T cells across untransduced (WT) and different gene-knockout backgrounds (3KO+TCR, 4KO+TCR). Data are representative of three experiments.

Three distinct therapeutic TCRs were utilized: (1) MAGEα-D28H & β-F51H TCR, a mechano-sensitized receptor recognizing HLA-A1-MAGEA3 [20]; (2) TAK1 mut10 TCR, also mechano-sensitized, targeting HLA-A24-WT1 [20]; and (3) TCR6, identified in our laboratory, recognizing HLA-A11-EBNA3B. The positive expression rates for exogenous TCR and HLA-E reached up to 35% and 85%, respectively (Figures 1E–G).

### *In Vitro* Cytotoxicity of TASTE-T Cells

The cytotoxic potential of TASTE-T cells was compared to that of unedited TCR-T cells *in vitro*. For the MAGEα-D28H & β-F51H TCR, the melanoma cell line A375 served as target cells; for TAK1 mut10 TCR, osteosarcoma 143B cells overexpressing HLA-A24-WT1 were used; and for TCR6, lymphoma K562 cells expressing HLA-A11 and EBNA3B were employed. Co-culture assays demonstrated that TASTE-T cells (3KO+TCR, 4KO+TCR) exhibited comparable tumor necrosis factor (TNF) expression levels relative to unedited TCR-T cells (WT+TCR) (Figures 2A–D). Both MAGEα-D28H & β-F51H TCR and TAK1 mut10 TCRs are CD8-dependent; accordingly, TASTE-T cells transduced with these TCRs maintained CD8 dependency, showing minimal TNF expression in CD4^+^ T cells (Figures 2B, C). Conversely, TCR6 is CD8-independent, and TCR6-transduced TASTE-T cells displayed robust TNF production upon antigen stimulation in both CD4^+^ and CD8^+^ T cells, indicating preservation of TCR coreceptor dependency (Figure 2D).

**Figure 2.**
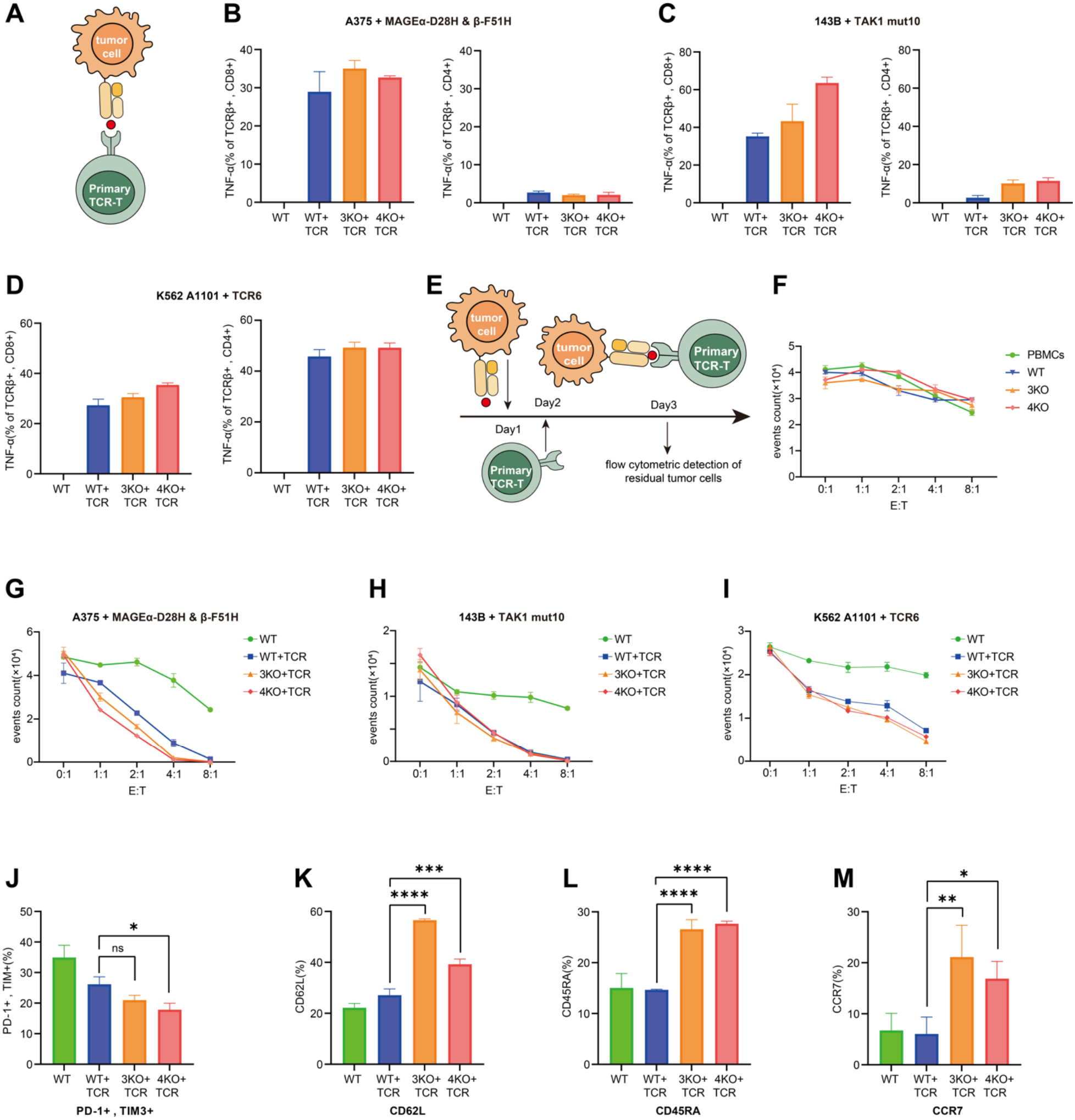
*In vitro* activation, cytotoxic function, and phenotypic characterization of TCR-T cells. (A) Schematic illustration of the T cell activation assay. (B–D) Activation levels of MAGEα-D28H & β-F51H (B), TAK1 mut10 (C), and TCR6 (D) TCR-T cells (WT, WT+TCR, 3KO+TCR, and 4KO+TCR groups) following co-culture with corresponding target cells, as assessed by the percentages of TNF-secreting CD8^+^ and CD4^+^ T cells. (E) Schematic diagram of the *in vitro* cytotoxicity assay. (F) Baseline cytotoxic effects of untransduced PBMCs and different genotypes of T cells (without specific TCR) against target cells. (G–I) *In vitro* cytotoxicity of MAGEα-D28H & β-F51H (G), TAK1 mut10 (H), and TCR6 (I) TCR-T cells against target cells at various effector-to-target (E: T) ratios. The number of residual tumor cells was evaluated by flow cytometry. (J) Exhaustion phenotype of MAGEα-D28H & β-F51H TCR-T cells, as assessed by the percentage of PD-1 and TIM-3 double-positive cells. (K) Memory phenotype of MAGEα-D28H & β-F51H TCR-T cells, as assessed by the expression of CD62L, CD45RA, and CCR7. Data are representative of three experiments. Data are shown as means ± SD. Statistical analysis was performed using two-tailed unpaired Student’s *t*-tests. n.s., not significant; \**P* < 0.05; \*\**P* < 0.01; \*\*\**P* < 0.001; \*\*\*\**P* < 0.0001.

Cytotoxicity assays conducted at varying effector-to-target (E: T) ratios revealed that TASTE-T cells exhibited slightly enhanced or equivalent cytotoxicity compared to unedited TCR-T cells (Figures 2G–I). Notably, MAGEα-D28H & β-F51H TCR- and TCR6-transduced TASTE-T cells demonstrated superior cytotoxicity relative to their unedited counterparts (Figures 2G, I). Phenotypic analysis of exhaustion and memory markers in MAGEα-D28H & β-F51H TCR-transduced T cells showed that the 4KO+TCR group had significantly reduced PD-1+ TIM-3+ populations compared to WT+TCR group, indicating diminished exhaustion (Figure 2J). Both 3KO+TCR and 4KO+TCR groups exhibited elevated expression of CD62L, CD45RA, and CCR7, suggestive of an enhanced memory phenotype following tumor stimulation (Figures 2K–M). Collectively, these findings indicate that TASTE-T cells possess effector functions comparable to or slightly exceeding those of unedited TCR-T cells *in vitro*.

### Transcriptomic profiling of TASTE-T cells

To elucidate transcriptomic characteristics associated with different TCR-T cell genotypes post tumor stimulation, bulk RNA sequencing was performed. Principal component analysis (PCA) revealed distinct clustering based on genotype and stimulation status for both MAGEα-D28H & β-F51H (Figure 3A) and TAK1 mut10 (Figure 3G) TCR-T cells, with principal component 1 accounting for 87.4% and 85.2% of variance, respectively. This underscores genotype and stimulation as primary determinants of transcriptomic variation. Activation scores indicated significant upregulation upon stimulation across all groups, with 3KO and 4KO TASTE-T cells generally exhibiting higher activation than WT TCR-T cells under both unstimulated and stimulated conditions (Figures 3B, 3H).

**Figure 3.**
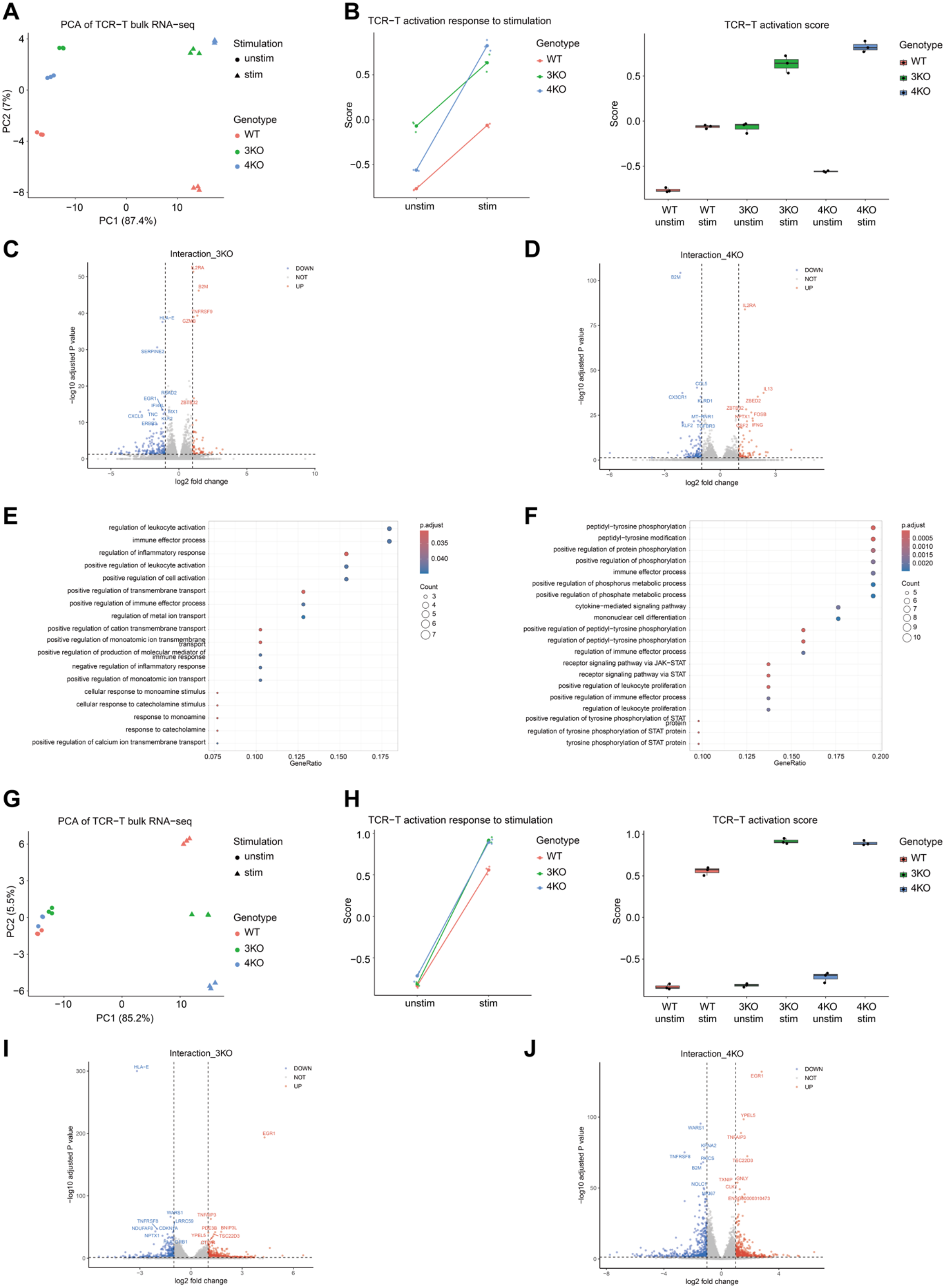
Transcriptomic profiling of TCR-T cells following tumor cell co-culture. (A–F) RNA-seq analysis of MAGEα-D28H & β-F51H TCR-T cells co-cultured with A375 cells. Analyzed groups included WT, 3KO, and 4KO TCR-T cells under unstimulated (unstim) or stimulated (stim) conditions. (A) Principal component analysis (PCA) of bulk RNA-seq data. (B) TCR-T activation scores. Left: dynamic changes in activation scores from unstimulated to stimulated states across genotypes. Right: boxplots summarizing activation scores across the six experimental groups. (C, D) Volcano plots displaying differentially expressed genes (DEGs) with significant interaction effects between genotype and stimulation in 3KO (C) and 4KO (D) groups. Red and blue dots indicate significantly upregulated and downregulated genes, respectively. (E, F) Gene Ontology (GO) enrichment analysis of biological processes for DEGs in the 3KO (E) and 4KO (F) groups. Dot size represents gene number count; color indicates adjusted P-value. (G–J) RNA-seq analysis of TAK1 mut10 TCR-T cells co-cultured with 143B cells. Analyzed groups included WT, 3KO, and 4KO TCR-T cells under unstimulated (unstim) or stimulated (stim) conditions. (G) PCA of bulk RNA-seq data. (H) TCR-T activation scores. Left: dynamic changes in activation scores from unstimulated to stimulated states across genotypes. Right: boxplots summarizing activation scores across the six experimental groups. (I, J) Volcano plots of DEGs with significant interaction effects between genotype and stimulation in 3KO (I) and 4KO (J) groups. Red and blue dots indicate significantly upregulated and downregulated genes, respectively.

Differential expressed genes (DEGs) analysis identified significant genotype-stimulation interaction effects, with 3KO and 4KO TASTE-T cells groups showing marked upregulation of immediate early genes (e.g., EGR1, FOS, FOSB) in both TCR-T models (Figures 3C, D, I, J). Gene Ontology (GO) enrichment analysis revealed that in the MAGEα-D28H & β-F51H TCR model, 3KO TASTE-T cells DEGs were enriched in leukocyte activation, immune effector processes, and inflammatory response regulation (Figure 3E), whereas 4KO TASTE-T cells DEGs were enriched in peptidyl-tyrosine phosphorylation, immune effector processes, and JAK-STAT signaling pathways (Figure 3F).

In the co-culture system involving MAGEα-D28H & β-F51H TCR-T cells with A375 tumor cells, volcano plot analyses demonstrated that, relative to the unedited WT TCR-T cells group, multiple immediate early response genes—including EGR1, FOS, FOSB, JUN, and NPTX1—were markedly upregulated in both the 3KO and 4KO TASTE-T cells groups under stimulated conditions (Figures S1A, B). Subsequent Gene Ontology (GO) enrichment analysis elucidated the biological processes associated with these differentially expressed genes (DEGs). Specifically, in the 3KO TASTE-T cells group under unstimulated conditions, DEGs were significantly enriched in pathways related to blood vessel development, leukocyte differentiation, and regulation of the Wnt signaling pathway (Figure S1C). Upon stimulation, these DEGs predominantly participated in processes such as positive regulation of cytokine production, immune effector functions, and modulation of inflammatory responses (Figure S1D). Conversely, in the 4KO TASTE-T cells group, DEGs identified under unstimulated conditions were primarily enriched in developmental growth and Wnt signaling pathways (Figure S1E), whereas post-stimulation, enrichment was observed in processes including peptidyl-tyrosine phosphorylation, the JAK-STAT signaling cascade, immune effector activities, and regulation of leukocyte proliferation (Figure S1F).

Similarly, in the co-culture model of TAK1 mut10 TCR-T cells with 143B cells, volcano plot analyses revealed that, compared to the unedited WT TCR-T cells group, both the 3KO and 4KO TASTE-T cells groups exhibited significant upregulation of immediate early response genes such as EGR1, FOS, FOSB, and JUN under stimulated conditions (Figures S1G, H).

Collectively, these findings indicate that gene editing interventions (3KO and 4KO) substantially remodel the transcriptomic profile of TCR-T cells both prior to and following tumor cell stimulation. Notably, this remodeling is characterized by distinct heterogeneity in the activation and responsiveness of immediate early genes implicated in T cell activation.

### Mitigation of GvHR and HvGR in TASTE-T Cells

The potential reduction of graft-versus-host rejection (GvHR) by TASTE-T cells was assessed using PBMCs from an allogeneic donor as host cells. Co-culture of irradiated host cells with TASTE-T cells or unedited T cells from the same donor revealed significantly diminished cytotoxicity by TASTE-T cells against host cells, indicating substantial amelioration of GvHD (Figures 4A, C–E).

**Figure 4.**
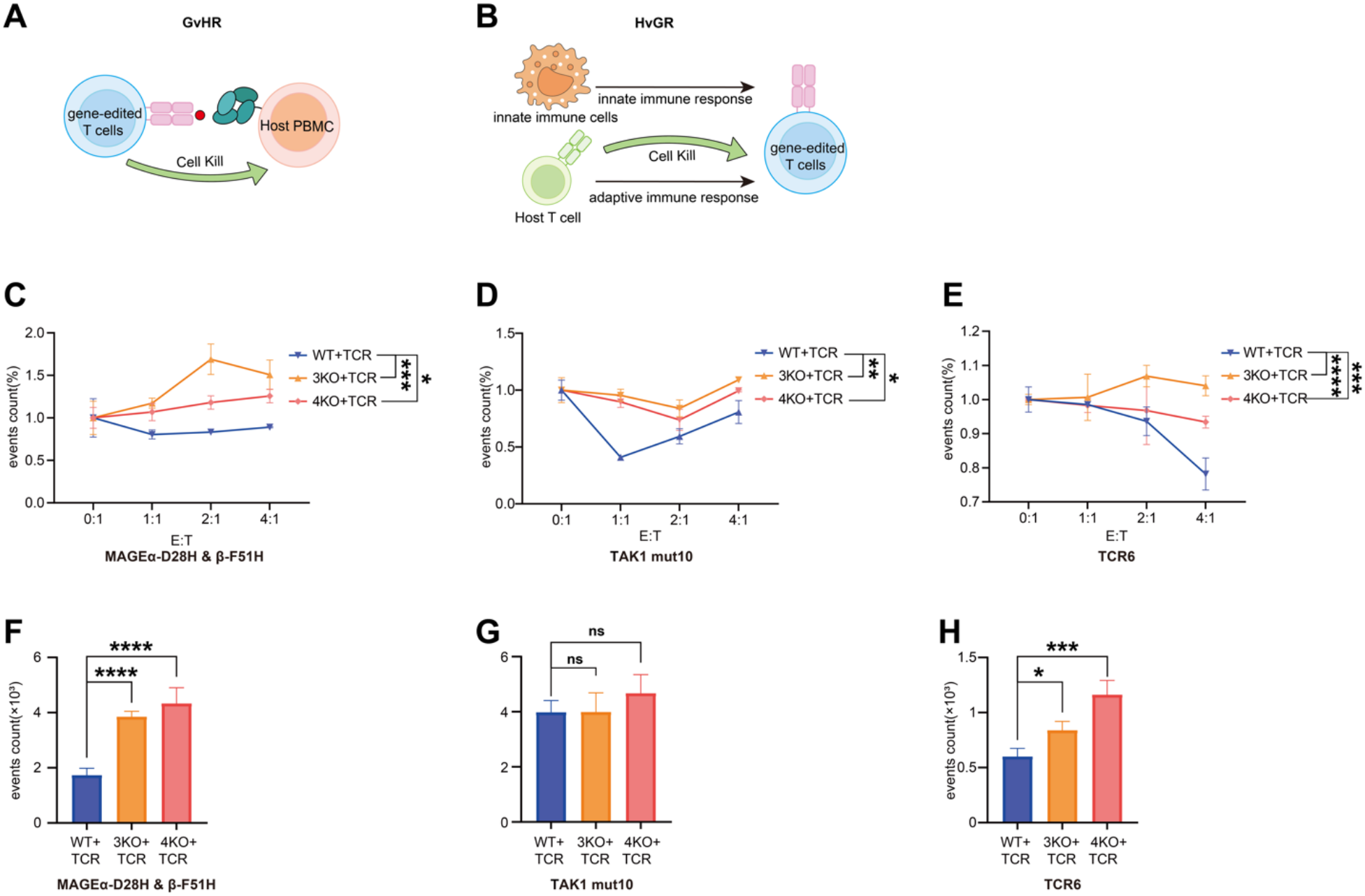
*In vitro* evaluation of Graft-versus-Host Rejection (GvHR) and Host-versus-Graft Rejection (HvGR) of gene-edited T cells. (A, B) Schematic illustrations of the *in vitro* immune response models. (A) GvHR model: gene-edited T cells act as effector cells targeting host PBMCs. (B) HvGR model: gene-edited T cells are targeted by host immune cells. (C–E) GvHR assay results. The effects of different effector cells (WT+TCR, 3KO+TCR, and 4KO+TCR) on target cells at various effector-to-target (E: T) ratios are shown (as assessed by events count (%)). Evaluated in MAGEα-D28H & β-F51H (C), TAK1 mut10 (D), and TCR6 (E) TCR-T cell groups, respectively. (F–H) HvGR assay results. The survival/residual counts of different target cells (WT+TCR, 3KO+TCR, and 4KO+TCR) following stimulation with host PBMCs are shown (as assessed by events count (x10³)). Evaluated in MAGEα-D28H & β-F51H (F), TAK1 mut10 (G), and TCR6 (H) TCR-T cell groups, respectively. Data are representative of three experiments. Data are shown as means ± SD. Statistical analysis was performed using two-tailed unpaired Student’s *t*-tests. n.s., not significant; \**P* < 0.05; \*\**P* < 0.01; \*\*\**P* < 0.001; \*\*\*\**P* < 0.0001.

To evaluate host-versus-graft rejection (HvGR), irradiated TASTE-T or unedited T cells were co-cultured with host PBMCs. TASTE-T cells exhibited significantly enhanced viability compared to unedited cells in the MAGEα-D28H & β-F51H TCR and TCR6 models, demonstrating reduced HvGR (Figures 4B, F, H). However, no significant HvGR amelioration was observed in the TAK1 mut10 TCR model (Figure 4G).

### *In Vivo* Cytotoxicity of TASTE-T Cells

The antitumor efficacy of TASTE-T cells was evaluated *in vivo* using immunodeficient NSG mice bearing flank-implanted A375 or 143B tumors. Allogeneic PBMCs were administered as host cells, followed by injection of TASTE-T cells or unedited TCR-T cells (Figures 5A, E). In the A375 and MAGEα-D28H & β-F51H TCR model, the 4KO+TCR group demonstrated significantly superior tumor control relative to WT+TCR, with complete response (CR) achieved in 4 of 6 mice versus 2 of 6 in the WT+TCR group (Figure 5D). The 3KO+TCR group exhibited tumor growth control superior to untreated controls but inferior to 4KO+TCR, suggesting suboptimal effector function or residual allo-rejection (Figure 5D).

**Figure 5.**
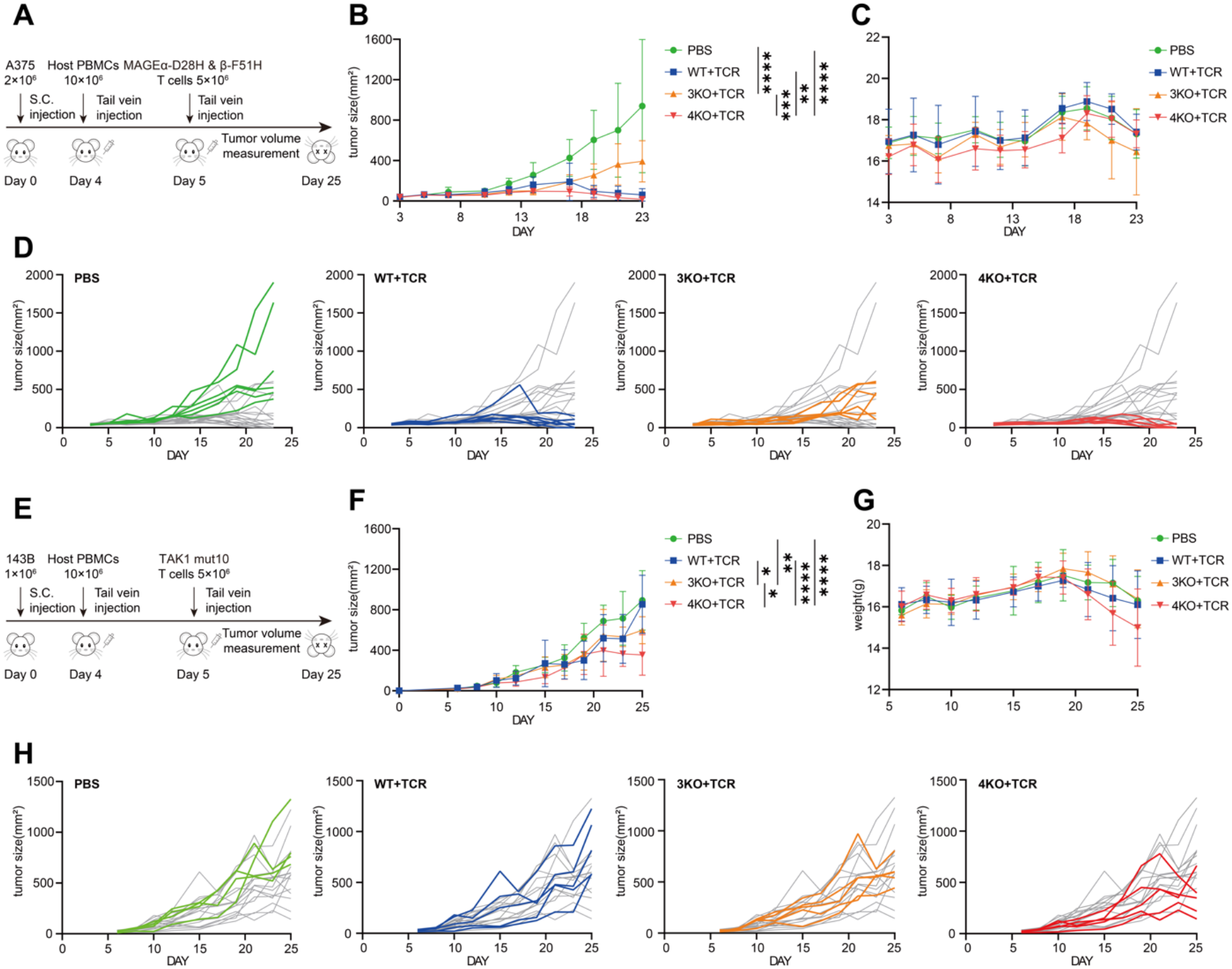
*In vivo* antitumor efficacy of TCR-T cells in tumor-bearing mouse models. (A–D) *In vivo* efficacy evaluation of MAGEα-D28H & β-F51H TCR-T cells. (A) Schematic illustration of the *in vivo* experimental design. A375 cells (2×10□) were subcutaneously (S.C.) inoculated on Day 0, host PBMCs (10×10□) were injected via the tail vein on Day 4, and MAGEα-D28H & β-F51H TCR-T cells (5×10□) were injected via the tail vein on Day 5. (B) Average tumor volume growth curves of mice in each group (mean ± SEM). (C) Body weight change curves of mice in each group. (D) Individual tumor growth curves for each group (thin gray lines represent data of individual mouse from other groups; thick colored lines represent data of individual mouse of each indicated group). (E–H) *In vivo* efficacy evaluation of TAK1 mut10 TCR-T cells. (E) Schematic illustration of the *in vivo* experimental design. 143B cells (1×10□) were subcutaneously (S.C.) inoculated on Day 0, host PBMCs (10×10□) were injected via the tail vein on Day 4, and TAK1 mut10 TCR-T cells (5×10□) were injected via the tail vein on Day 5. (F) Average tumor volume growth curves of mice in each group (mean ± SEM). (G) Body weight change curves of mice in each group. (H) Individual tumor growth curves for each group. (thin gray lines represent data of individual mouse from other groups; thick colored lines represent data of individual mouse of each indicated group). Data are representative of two experiments. Data are shown as means ± SEM. Statistical analysis was performed using two-tailed unpaired Student’s *t*-tests. n.s., not significant; \**P* < 0.05; \*\**P* < 0.01; \*\*\**P* < 0.001; \*\*\*\**P* < 0.0001.

Similarly, in the 143B and TAK1 mut10 TCR model, 4KO+TCR cells conferred significantly improved tumor control compared to WT+TCR (Figures 5F–H). The 3KO+TCR group showed significant tumor suppression relative to WT+TCR but was less effective than 4KO+TCR. These findings indicate that the 4KO-based TASTE-T cells effectively mediate tumor control *in vivo* in the presence of allogeneic PBMCs.

### Safety Assessment of TASTE-T Cells *In Vivo*

Toxicological evaluations were conducted in tumor-bearing mice treated with MAGEα-D28H & β-F51H or TAK1 mut10 TCR-T therapies. Complete blood counts revealed no statistically significant intergroup differences (Figures S2A, B; S3A, B). Serum biochemistry indicated hepatic injury across groups without significant differences; renal function, skeletal/cardiac muscle integrity, and electrolyte balance were generally preserved, except for mild abnormalities in the 3KO group without evidence of substantial organ damage Figures S2C; S3C).

In non-tumor-bearing mice, gross anatomical examination and organ weight measurements showed no significant lesions or differences among groups (Figures S4A, B; S5A, B). Hematological and biochemical parameters were within normal ranges without significant intergroup variation (Figures S4C–E; S5C–E). Collectively, these data indicate that TASTE-T cell therapies are safe and do not induce serious toxicity *in vivo*.

## Discussion

TCR-T cell therapies occupy a significant position within the current cell therapy landscape due to their capacity to target intracellular antigens, utilize the native immune receptor architecture to establish natural immunological synapses, enhance infiltration into solid tumors, and elicit a reduced incidence of cytokine release syndrome [28]. Multiple clinical trials have demonstrated that TCR-T cell therapies achieve objective response rates exceeding 40% in patients with advanced solid tumors [29–33]. Nevertheless, akin to other autologous cell therapies, the substantial cost associated with TCR-T cell therapies has impeded their development and broad clinical application in solid tumor treatment. Consequently, there is an urgent need to develop allogeneic TCR-T cell therapies to reduce costs and improve the quality of cell therapy products.

Allogeneic CAR-T cell therapies have been extensively developed, employing various target antigens alongside diverse gene-editing strategies to mitigate transplantation rejection caused by graft-versus-host disease (GvHD) and host-versus-graft rejection (HvGR) [23,34,35]. Typically, donor T cell TCRs are knocked out to prevent GvHD, while the expression of human leukocyte antigen (HLA) molecules on donor T cells is reduced to avert HvGR. Complete ablation of HLA Class I expression via β-2-microglobulin knockout may provoke natural killer (NK) cell-mediated rejection of allogeneic T cells; therefore, strategies such as overexpression of HLA-E or selective knockout of HLA-A and HLA-B are commonly employed [22]. However, reports on allogeneic TCR-T cell therapies remain scarce, thereby limiting the advancement and application of both allogeneic and TCR-T cell therapies [26].

Given the absence of systematic evaluations of gene-editing strategies for the development and assessment of allogeneic TCR-T cell therapies targeting solid tumors, we investigated two distinct gene-editing approaches across two solid tumor models and one hematological model. Utilizing CRISPR-Cas9 ribonucleoprotein (RNP) electroporation as the primary delivery method, we examined: (1) a strategy involving knockout of β-2-microglobulin, CIITA, and TRAC genes with concurrent overexpression of tumor antigen-specific TCR and HLA-E (designated as the 3KO method); and (2) a strategy entailing knockout of HLA-A, HLA-B, CIITA, and TRAC genes with overexpression of tumor antigen-specific TCR (designated as the 4KO method). Both approaches maintained a certain level of HLA Class I expression to prevent host NK cell-mediated cytotoxicity. Our results demonstrated that both strategies yielded TCR-T cells with high gene knockout efficiency and effective transgene overexpression. *In vitro* assays assessing GvHD and HvGR indicated that both methods significantly reduced allogeneic rejection relative to unedited T cells.

We evaluated the universal TCR-T cell therapies in two solid tumor models, melanoma and osteosarcoma. The mechano-sensitized TCRs developed in our laboratory were incorporated into the universal TCR-T cell therapies for these solid tumor models, representing the first application of universal mechano-sensitized TCR-T cell therapy. The 4KO strategy exhibited superior tumor control *in vivo* compared to unedited TCR-T cells or the 3KO strategy in the presence of allogeneic PBMCs. Notably, in the A375 melanoma model, the 4KO+TCR approach achieved a complete response rate of 67% in solid tumor treatment. Based on these findings, we recommend the 4KO strategy for the generation of universal TCR-T cells intended for solid tumor therapy.

While our study provides proof-of-concept for universal TCR-T cell therapy targeting solid tumors *in vivo*, several issues warrant further investigation. First, given that RNP electroporation substantially diminishes cell viability and proliferative capacity, alternative gene-editing modalities, such as adeno-associated virus (AAV)-mediated locus-specific knock-in, should be explored to enhance the persistence of universal TCR-T cells *in vivo* [26]. Second, novel targets should be identified to further mitigate GvHD and HvGR in universal TCR-T cell therapies. For instance, recent research has demonstrated that deletion of signal peptide peptidase-like 3 (SPPL3) in primary T cells reduces allogeneic immune responses and may facilitate the production of universal T cells [36]. Additionally, overexpression of the HIV Nef protein has been shown to decrease HLA Class I expression and reduce activation-induced T cell apoptosis [37]. Finally, advanced preclinical models, including tumor organoids and patient-derived xenografts (PDX), should be employed to rigorously assess the efficacy and safety of universal TCR-T cell strategies.

## Materials and Methods

### Cell lines

The A375, 143B and K562 cells were purchased from the American Type Culture Collection (ATCC). The LentiX cell line was obtained from TaKaRa. The A375, 143B and LentiX cells were maintained in complete DMEM (Gibco, Cat# C11995500BT) supplemented with 10% FBS and penicillin/streptomycin. The K562 cell was cultured in complete RPMI 1640 medium (Gibco, Cat# C11875500BT) supplemented with 10% fetal bovine serum (FBS; Excell, Cat# FSD500) and penicillin/streptomycin (BBI, Cat# E607011-0100).

### Animals

6- to 8-week-old female NOD.Cg-PrkdcscidIL 2rgtm1Sug/JicCrl (NOG) mice (#408) (Beijing VitalRiver Laboratory Animal Technology) were used for *in vivo* study. Animals were maintained in the animal facility of Center for Excellence in Molecular Cell Science, Chinese Academy of Sciences. All study protocols were approved by the Institutional Animal Care and Use Committee (IACUC) of Center for Excellence in Molecular Cell Science, Chinese Academy of Sciences.

### Production of TASTE-T cells

For the production of 4KO-based TASTE-T cells, six-well plates were coated with 2.5 μg/ mL anti-human CD3 antibody (OKT3 clone). PBMCs (HLA typing: A02:01, 02:06; B15:01, 40:01) were thawed and seeded into the coated plates at a density of 1 × 10□ cells per well, and then stimulated with anti-CD3/CD28 antibodies for 48–72 hours. Concurrently, for lentivirus production, LentiX cells were plated at 0.4 × 10□/ mL in six-well plates (2 mL per well) or in 10 cm dishes (4.8 × 10□ cells in 12 mL medium). Subsequently, using PEI transfection reagent, pHR TCR (750 ng), psPAX (500 ng), and pMD2G (250 ng) were mixed per well in Opti MEM, vortexed, allowed to incubate, and then added dropwise to the LentiX cells. Viral supernatants were collected at 48 hours post-transfection and stored for later use. After activation, primary T cells were divided into two groups: a blank control group (without sgRNA) and an experimental group (simultaneously supplemented with four sgRNAs targeting HLA-A, HLA-B, TRAC, and CIITA), and electroporation was performed following the standard protocol. Immediately after electroporation, cells from each group were seeded into 12 well plates at 0.5 × 10□ cells per well, with complete medium for primary T cells, collected lentiviral supernatant (containing 8 μg/mL polybrene), and IL-2, followed by the first spin infection. On the next day, part of the supernatant was gently aspirated and replaced with fresh viral supernatant for a second spin infection. Subsequently, the transduction efficiency was assessed, and total cell numbers were counted every 3 days using 0.4% trypan blue. Meanwhile, the proportions and absolute numbers of CD4^+^ and CD8^+^ T cells were determined by flow cytometry to evaluate proliferation efficiency. After sufficient cell expansion, the cells were harvested for subsequent *in vitro* functional assays.

For the production of 3KO-based TASTE-T cells, six-well plates were coated with 2.5 μg/mL anti human CD3 antibody (OKT3 clone). After thawing, PBMCs were seeded into the coated plates at 1 × 10□ cells per well and stimulated for activation. Concurrently, LentiX cells were plated, and the two expression plasmids, pHR-TCR and pHR HLA-E SCT, were co transfected with the lentiviral packaging plasmids (psPAX and pMD2G) using PEI transfection reagent. Viral supernatants were collected at 48 h and 72 h post transfection and stored for later use. Activated primary T cells were then subjected to electroporation and divided into a control group (without sgRNA) and an experimental group, in which three sgRNAs targeting β2M, CIITA, and TRAC were simultaneously introduced for gene knockout. After electroporation, cells from each group were seeded into culture plates at 0.5 × 10□ cells per well, supplemented with complete medium, the 48 h TCR viral supernatant, polybrene (8 μg/mL), and IL 2, and subjected to the first spin infection (800 × g, 90 min, 30 °C). The next day, most of the supernatant was gently aspirated, and fresh 72 h TCR viral supernatant and HLA-E viral supernatant (2 mL each) were added, along with additional polybrene and IL-2, followed by a second spin infection under the same conditions. Subsequently, the transduction efficiency was determined, and total cell numbers were counted every 3 days using 0.4% trypan blue. Meanwhile, the proportions and absolute numbers of CD4^+^ and CD8^+^ T cells were assessed by flow cytometry to calculate the proliferation efficiency. After sufficient expansion, the cells were harvested for subsequent *in vitro* functional assays.

### *In Vitro* Assessment of the GvHD Toxicity of TASTE-T Cells

Allogeneic peripheral blood mononuclear cells, or host PBMCs (P122111510C) were thawed one day before the experiment. On the day of the assay, the host PBMCs were irradiated with 20 Gy and labelled with CFSE for 5 min in the dark. The tested cell preparations were generated from PBMCs (P123080102C) and comprised 3KO+HLA-E+TCR, 4KO+TCR and WT+TCR cells and are collectively referred to as TASTE-T cells hereafter. WT+TCR cells served as mock-electroporation controls and underwent electroporation without sgRNA. TASTE-T cells were counted and seeded at 0.05 × 10□ cells per well. The irradiated, CFSE-labelled host PBMCs were then added at host PBMC: TASTE-T ratios of 0:1, 1:1, 2:1 and 4:1. Based on the fixed number of seeded TASTE-T cells, these ratios corresponded to 0, 0.05 × 10□, 0.10 × 10□ and 0.20 × 10□ host PBMCs per well, respectively. Each condition was established in replicate wells, and all wells were adjusted to the same final volume with complete culture medium. The cells were co-cultured for 3 days at 37°C with 5% CO_2_. At the end of the co-culture period, the cells were harvested by centrifugation at 400 × g for 5 min and stained with Fixable Viability Dye eFluor 780 (65-0865-18) for 30 min on ice. Following staining, the cells were washed, resuspended in FACS buffer and analysed by flow cytometry using a fixed acquisition volume of 80 μL. After singlet gating, TASTE-T cells were identified as the CFSE-negative population, and the number and percentage of viable TASTE-T cells were determined to evaluate the potential toxicity of host PBMCs towards TASTE-T cells.

### *In Vitro* Assessment of the HvGR Toxicity of TASTE Cells

Host PBMCs (P122111510C) were thawed one day before the experiment. On the day of the assay, the host PBMCs were labelled with CFSE for 5 min in the dark and counted before seeding at 0.05 × 10□ cells per well. The tested cell preparations were generated from PBMCs (P123080102C) and comprised 3KO+HLA-E+TCR, 4KO+TCR and WT+TCR cells and are collectively referred to as TASTE-T cells hereafter. WT+TCR cells served as mock-electroporation controls and underwent electroporation without sgRNA. The TASTE-T cells were irradiated with 20 Gy and then added at TASTE: host PBMC ratios of 0:1, 1:1, 2:1 and 4:1. Based on the fixed number of seeded host PBMCs, these ratios corresponded to 0, 0.05 × 10□, 0.10 × 10□ and 0.20 × 10□ TASTE cells per well, respectively. Each condition was established in replicate wells, and all wells were adjusted to the same final volume with complete culture medium. The cells were co-cultured for 3 days at 37°C with 5% CO_2_. At the end of the co-culture period, the cells were harvested by centrifugation at 400 × g for 5 min and stained with Fixable Viability Dye eFluor 780 (65-0865-18). Following staining, the cells were washed, resuspended in FACS buffer and analysed by flow cytometry. Singlets and viable CFSE-positive host PBMCs were sequentially gated, and the number of host PBMCs was determined to evaluate the response induced by the different TASTE-T cell preparations.

### *In vitro* cytotoxicity assay

The cytotoxic activity of TASTE-T cells was evaluated using three antigen-specific TCR-target cell systems: MAGE-specific TCR-T cells against A375 cells, TAK1-specific TCR-T cells against 143B cells, and EBV TCR6 T cells against K562 cells expressing the corresponding HLA molecule and EBNA3B.

Target cells were resuspended in PBS and labeled with CFSE at a 1:2000 dilution for 5 min in the dark. After labeling, the cells were adjusted to a density of 2x10^5^ cells/ mL and seeded into 96-well flat-bottom plates at 100 μL per well. Where applicable, target cells were allowed to adhere overnight before addition of effector cells. TASTE-T cells and the indicated control T-cell populations were then added at effector-to-target (E: T) ratios of 0:1, 0.5:1; 1:1,2:1,4:1, and 8:1. Each condition was prepared in triplicate, and effector and target cells were co-cultured for 24 h at 37□.

After co-culture, plates were centrifuged at 400 g for 5 min and the supernatant was removed. For adherent target-cell lines, 30 μL trypsin was added to each well and cells were incubated at 37 □ for 5 min. Cells were subsequently resuspended in 150 μL FACS buffer, centrifuged, and stained with Fixable Viability Dye EF780 in a final volume of 100 μL for 30 min on ice in the dark. Samples were analyzed by flow cytometry using a fixed acquisition volume of 80 μL per sample. Viable residual target cells were identified as CFSE-positive, viability-dye-negative cells, and *in vitro* cytotoxicity was evaluated by comparing the number of surviving target-cell events among the different E: T ratios and experimental groups.

### Intracellular cytokine staining assay

Antigen-induced activation of TASTE-T cells was assessed by intracellular TNF staining following co-culture with the corresponding cognate target cells. Three TCR-target cell systems, including the MAGE-A3, TAK1, and EBV TCR6 models, were evaluated independently using their respective target cells.

Target cells were adjusted to a density of 5x10^5^ cells/ mL and mixed with Brefeldin A at a 1:1000 dilution. A total of the target-cell suspension was transferred to each well of a 96-well U-bottom plate. TASTE-T cells and the indicated control T-cell populations were separately adjusted to 5x10^5^ cells/mL. For stimulated conditions, 100 μL of the T-cell suspension was added to wells containing target cells, whereas the corresponding T-cell populations cultured in the absence of target cells were included as unstimulated controls. Cells were incubated for 6 h at 37 □ in a humidified atmosphere containing 5 % CO_2_.

Following co-culture, cells were centrifuged at 400 g for 5min and the supernatant was removed. Surface staining was performed using APC anti-human CD4, Brilliant Violet 605™ anti-human CD8, and FITC anti-mouse TCR β chain Recombinant Antibody diluted 1:500 in FACS buffer. Cells were incubated with 30ul of the antibody mixture for 30 min on ice and subsequently washed with FACS buffer.

For intracellular cytokine staining, cells were fixed in 200 μl of 1.2% paraformaldehyde for 30min on ice. After fixation, cells were washed twice with 1×permeabilization buffer. PE/Cyanine7 anti-human TNF was diluted 1:100 in permeabilization buffer, and cells were stained in 100 μL of the antibody solution for 1 h on ice. Following staining, cells were washed sequentially with permeabilization buffer and FACS buffer and finally resuspended in 200 μL of FACS buffer for flow-cytometric analysis.

Antigen-induced activation was quantified as the frequency of TNF-positive cells within the TCR-positive T-cell population. CD4^+^ and CD8^+^ T-cell subsets were analyzed separately where indicated. For each TCR model, TNF responses following target-cell stimulation were compared with the corresponding unstimulated and model-specific control groups.

### *In vivo* efficacy, pharmacodynamics, pharmacokinetics, and toxicity of TASTE cells

Six to eight-week-old female NOG mice (n = 6 per group) were used for the study. Human immune system reconstitution was achieved by tail vein infusion of 10 × 10□ host human PBMCs, and successful reconstitution was verified by flow cytometry, defined as >30% human CD3⁺ cells in the peripheral blood. Subsequently, half of the mice were subcutaneously inoculated with 2 × 10□ tumor cells, while the remaining mice served as tumor free controls. When tumor volumes reached approximately 100 mm³, mice were randomized based on body weight and tumor volume, and then intravenously administered via the tail vein with 10 × 10□ test T cells (equivalent to the PBMC dose, with cell viability ≥80%) or an equal volume of PBS. Tumor free controls also received either T cells or PBS. During dynamic monitoring, tumor volumes were measured every 3 days (calculated as V = length × width² / 2), while body weight, food intake, activity, and fur condition were recorded. Blood was collected from the retro orbital venous plexus on days 3, 7, 14, 21, and 28, and serum and cell pellets were isolated for cytokine detection, blood biochemistry (ALT, AST, and creatinine), and flow cytometric phenotyping. Flow cytometric analyses included absolute counting of specific mTCR⁺ hCD3⁺ TASTE-T cells in peripheral blood to generate *in vivo* proliferation and clearance curves, as well as the percentages of T cell activation markers (CD25, CD69, PD 1) and intracellular cytokine positive cells (IFN γ, TNF). Clinical GvHD severity was dynamically assessed using a semi-quantitative scoring system (0–5) based on alopecia, weight loss, diarrhea, and activity. The incidence of GvHD, time to first onset, and mean clinical scores were recorded for each group. At the experimental endpoint or upon reaching preset euthanasia criteria (tumor volume >2000 mm³, body weight loss >20%, GvHD score ≥4, or moribund state), mice were uniformly dissected. Liver, spleen, lung, small intestine, and skin were harvested and examined, with pathological damage graded from 0 to 4 for each organ.

### Bulk RNA sequencing and transcriptomic analysis

Raw sequencing reads were aligned to the human reference genome (GRCh38) using STAR (2.7.11b)[38], and gene-level read counts were quantified using featureCounts (v1.6.4)[39]. Downstream analyses were performed in R using DESeq2. Genes with fewer than 20 total reads across all samples or fewer than 10 reads in at least three samples were excluded from downstream analysis.

Differential gene expression analysis was performed using DESeq2 with a design formula incorporating genotype, stimulation status, and their interaction (∼ Genotype * Stimulation)[40]. Wild-type (WT) and unstimulated cells were used as reference levels. Differential expression was evaluated between WT, 3KO, and 4KO TCR-T cells under unstimulated and stimulated conditions. Genotype-by-stimulation interaction analyses were additionally performed to assess genotype-dependent transcriptional responses to stimulation. Differentially expressed genes (DEGs) were defined by a Benjamini–Hochberg-adjusted P value ≤ 0.05 and an absolute log2 fold change ≥ 1. Volcano plots were generated using ggplot2.

Gene Ontology (GO) enrichment analysis was performed using the clusterProfiler R package with human gene annotations from org.Hs.eg.db[41]. Significantly upregulated DEGs were subjected to GO Biological Process enrichment analysis, with all genes retained after expression filtering used as the background gene universe. Enrichment was assessed using the Benjamini–Hochberg method with a P-value cutoff of 0.05 and a q-value cutoff of 0.2.

To evaluate T-cell activation-associated transcriptional activity, a study-specific activation gene signature comprising CD69, IL2RA, TNFRSF9, TNFRSF4, NR4A1, NR4A2, NR4A3, EGR1, EGR2, EGR3, FOS, JUN, JUNB, IRF4, BATF, and NFKBIA was analyzed. Variance-stabilized expression values were obtained using DESeq2 and standardized to gene-wise Z-scores across all samples. An activation score was calculated for each sample as the mean Z-score of the signature genes represented in the expression matrix. Activation scores were compared using linear models incorporating genotype, stimulation status, and their interaction.

### Statistical analysis

Student *t*-tests, two-way ANOVA, and Mantel-Cox tests were performed using GraphPad Prism.

## Data Availability

Further information and requests for resources and reagents should be directed to and will be fulfilled by the lead contact, Xiang Zhao.

## Author Contributions

J.W., T.H., X.Z. conceived the project. X.Z. wrote the manuscript with input from all the authors. T.H., S.W., L.L., B.P., J.W. did the production of TASTE-T cells, GvHD, HvGR, and *in vitro* cytotoxicity experiments. T.H., S.W., L.L., B.P. did *in vivo* experiments and TILs isolation. X.W. analyzed bulk RNA sequencing data. X.Z. obtained the funding and supervised the research.

## Declaration of generative AI and AI-assisted technologies in the manuscript preparation process

During the preparation of this work the author(s) used wordvice AI in order to polish English language. After using this tool/service, the author(s) reviewed and edited the content as needed and take(s) full responsibility for the content of the published article.

---

**Figure S1.**
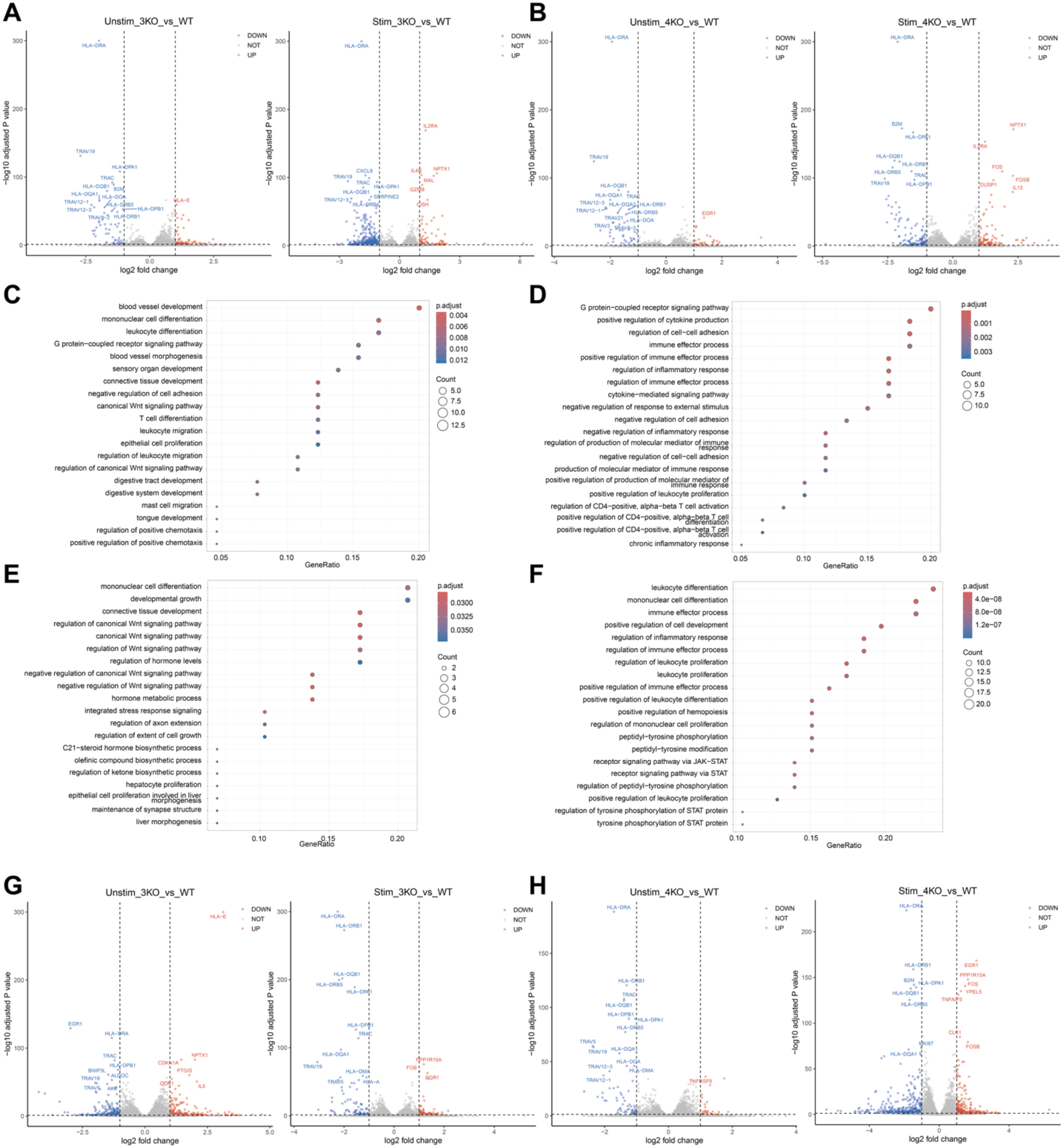
Transcriptomic profiling of TCR-T cells following co-culture with tumor cells. (A–F) RNA-seq analysis of MAGEα-D28H & β-F51H TCR-T cells co-cultured with A375 cells. (A) Volcano plots showing differentially expressed genes (DEGs) between 3KO and WT TCR-T cells under unstimulated (Unstim) and stimulated (Stim) conditions. Red and blue dots indicate significantly upregulated and downregulated genes, respectively. (B) Volcano plots showing DEGs between 4KO and WT TCR-T cells under unstimulated and stimulated conditions. Red and blue dots indicate significantly upregulated and downregulated genes, respectively. (C) Gene Ontology (GO) enrichment analysis of DEGs for 3KO vs WT under unstimulated conditions. Dot size represents gene count; color indicates adjusted P-value. (D) GO enrichment analysis of DEGs for 3KO vs WT under stimulated conditions. Dot size represents gene count; color indicates adjusted P-value. (E) GO enrichment analysis of DEGs for 4KO vs WT under unstimulated conditions. Dot size represents gene count; color indicates adjusted P-value. (F) GO enrichment analysis of DEGs for 4KO vs WT under stimulated conditions. Dot size represents gene count; color indicates adjusted P-value. (G–H) RNA-seq analysis of TAK1 mut10 TCR-T cells co-cultured with 143B cells. (G) Volcano plots showing DEGs between 3KO and WT TCR-T cells under unstimulated and stimulated conditions. Red and blue dots indicate significantly upregulated and downregulated genes, respectively. (H) Volcano plots showing DEGs between 4KO and WT TCR-T cells under unstimulated and stimulated conditions. Red and blue dots indicate significantly upregulated and downregulated genes, respectively.

**Figure S2.**
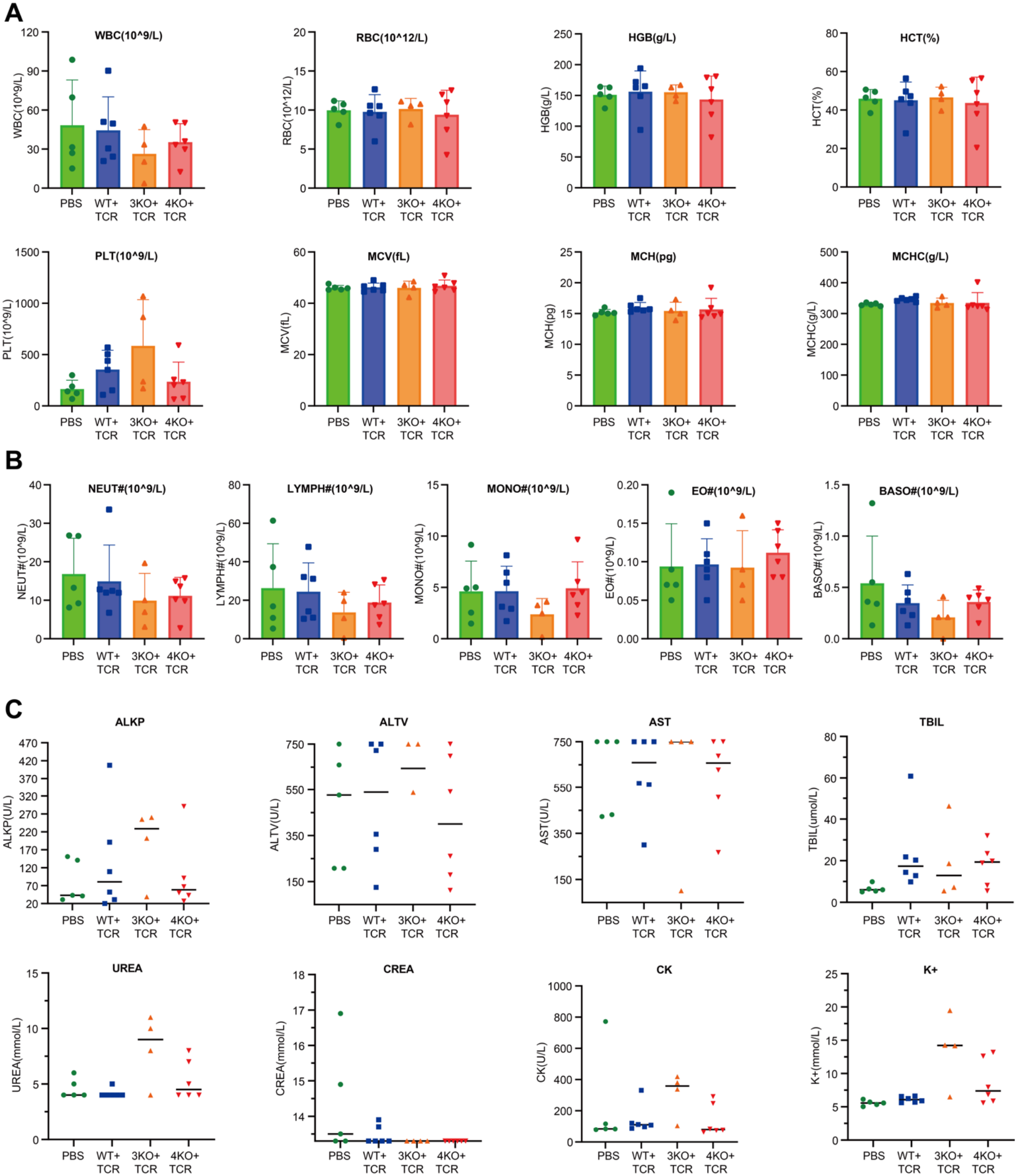
Terminal toxicological evaluation of tumor-bearing immunodeficient mice after infusion of host PBMCs followed by allogeneic MAGEα-D28H & β-F51H TCR-T cell therapy. (A) Complete blood count, including white blood cell count, red blood cell count, hemoglobin, hematocrit, platelet count, mean corpuscular volume, mean corpuscular hemoglobin, and mean corpuscular hemoglobin concentration. (B) Absolute counts of peripheral blood leukocyte subsets, including absolute neutrophil, lymphocyte, monocyte, eosinophil, and basophil counts. (C) Serum biochemistry, including ALKP (alkaline phosphatase), ALT (alanine aminotransferase), AST (aspartate aminotransferase), TBIL (total bilirubin), UREA (urea), CREA (creatinine), CK (creatine kinase), and K+ (potassium ion). ALKP, ALT, AST, and TBIL were used to assess liver function; UREA and CREA were used to assess renal function; CK was used to assess skeletal and cardiac muscle injury; and K+ was used to assess electrolyte balance.

**Figure S3.**
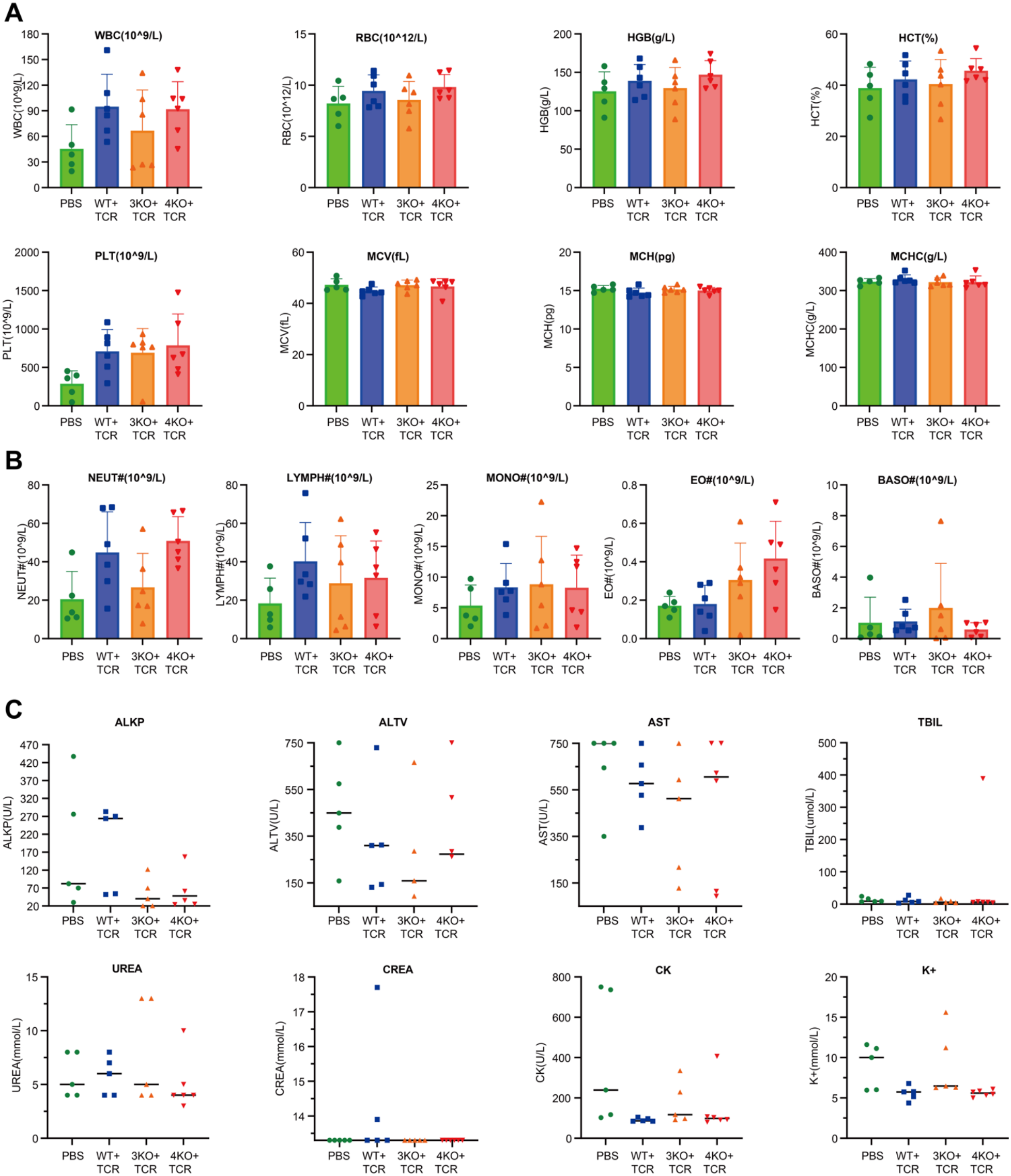
Terminal toxicological evaluation of tumor-bearing immunodeficient mice after infusion of allogeneic PBMCs followed by TAK1 mut10 TCR-T cell therapy. (A) Complete blood count, including white blood cell count, red blood cell count, hemoglobin, hematocrit, platelet count, mean corpuscular volume, mean corpuscular hemoglobin, and mean corpuscular hemoglobin concentration. (B) Absolute counts of peripheral blood leukocyte subsets, including absolute neutrophil, lymphocyte, monocyte, eosinophil, and basophil counts. (C) Serum biochemistry, including ALKP (alkaline phosphatase), ALT (alanine aminotransferase), AST (aspartate aminotransferase), TBIL (total bilirubin), UREA (urea), CREA (creatinine), CK (creatine kinase), and K+ (potassium ion). ALKP, ALT, AST, and TBIL were used to assess liver function; UREA and CREA were used to assess renal function; CK was used to assess skeletal and cardiac muscle injury; and K+ was used to assess electrolyte balance.

**Figure S4.**
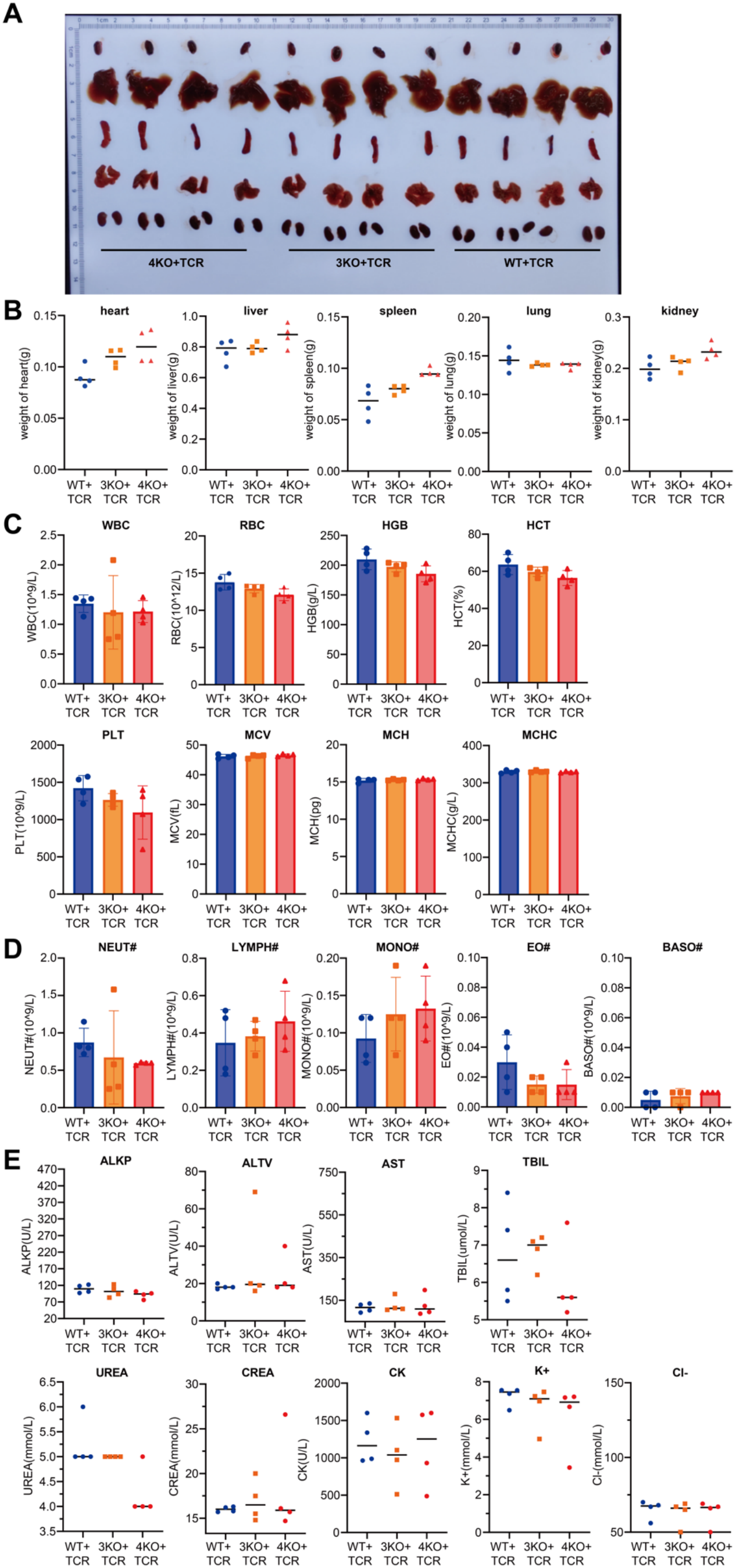
Terminal toxicological evaluation of non-tumor-bearing immunodeficient mice after infusion of host PBMCs followed by allogeneic MAGEα-D28H & β-F51H TCR-T cell therapy. (A) Observation of major organs, including the heart, liver, spleen, lung, and kidney. (B) Quantification of major organ weights, including the heart, liver, spleen, lung, and kidney. (C) Complete blood count, including white blood cell count, red blood cell count, hemoglobin, hematocrit, platelet count, mean corpuscular volume, mean corpuscular hemoglobin, and mean corpuscular hemoglobin concentration. (D) Absolute counts of peripheral blood leukocyte subsets, including absolute neutrophil, lymphocyte, monocyte, eosinophil, and basophil counts. (E) Serum biochemistry, including ALKP (alkaline phosphatase), ALT (alanine aminotransferase), AST (aspartate aminotransferase), TBIL (total bilirubin), UREA (urea), CREA (creatinine), CK (creatine kinase), K+ (potassium ion), and Cl− (chloride ion). ALKP, ALT, AST, and TBIL were used to assess liver function; UREA and CREA were used to assess renal function; CK was used to assess skeletal and cardiac muscle injury; and K+ and Cl− were used to assess electrolyte balance.

**Figure S5.**
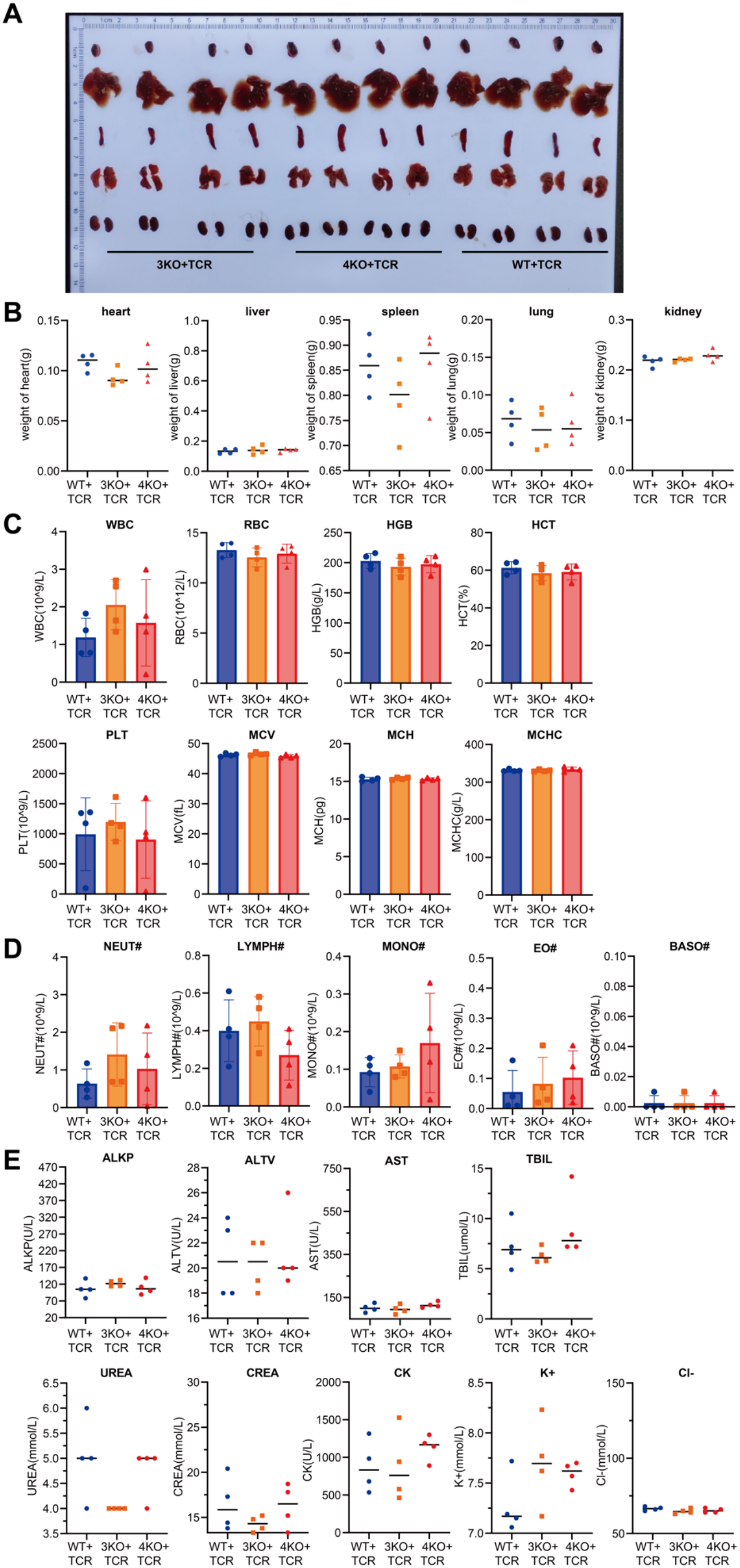
Terminal toxicological evaluation of non-tumor-bearing immunodeficient mice after infusion of host PBMCs followed by TAK1 mut10 TCR-T cell therapy. (A) Observation of major organs, including the heart, liver, spleen, lung, and kidney. (B) Quantification of major organ weights, including the heart, liver, spleen, lung, and kidney. (C) Complete blood count, including white blood cell count, red blood cell count, hemoglobin, hematocrit, platelet count, mean corpuscular volume, mean corpuscular hemoglobin, and mean corpuscular hemoglobin concentration. (D) Absolute counts of peripheral blood leukocyte subsets, including absolute neutrophil, lymphocyte, monocyte, eosinophil, and basophil counts. (E) Serum biochemistry, including ALKP (alkaline phosphatase), ALT (alanine aminotransferase), AST (aspartate aminotransferase), TBIL (total bilirubin), UREA (urea), CREA (creatinine), CK (creatine kinase), K+ (potassium ion), and Cl− (chloride ion). ALKP, ALT, AST, and TBIL were used to assess liver function; UREA and CREA were used to assess renal function; CK was used to assess skeletal and cardiac muscle injury; and K+ and Cl− were used to assess electrolyte balance.

